# Persistence and spread of the malaria-blocking symbiont *Microsporidia MB* in *Anopheles arabiensis*

**DOI:** 10.64898/2026.12.09.772800

**Authors:** Priscille Barreaux, Steeven B. Affognon, Stancy M. Omboye, Mwatum M. Alakonya, Collins Odongo, Polycarp O. Okumu, Syprine A. Odera, Dylan M. Nyabuti, Ziada M. Kiwanuka, Allan Nganga Muohi, Jeremy K. Herren

**Affiliations:** International Centre of Insect Physiology and Ecology (icipe), Nairobi, Kenya; Department of Mathematics, University of Nairobi, Nairobi, Kenya

**Keywords:** horizontal transmission, maternal inheritance, sex-biased transmission, infection intensity, *Plasmodium falciparum*

## Abstract

Symbiont-based malaria control requires a microbe that both blocks parasite transmission and persists across mosquito generations. *Microsporidia MB* (MB) blocks *Plasmodium falciparum* in *Anopheles arabiensis* and is a malaria-control candidate. It spreads vertically, from mother to offspring and sexually at mating, but each route’s contribution to persistence is unknown. Here we combine multigenerational colony screening, fitness assays and reciprocal crosses. Without artificial selection, MB prevalence in the founder colony rose from 16.1% to 85.7% over 32 generations (12,555 mosquitoes screened), while infection intensity rose for ∼15 generations before plateauing, with high-intensity infections rising from 72.3% to 95.3%. We compared two pairs of MB-positive and MB-negative sister lines, one split from a single cohort of MB-positive mothers and one generated by reciprocal intercrosses on a shared genetic background, alongside four unselected MB-positive lines. Neither pair showed a consistent fitness cost, and across all eight lines the MB-negative lines fell within the range of MB-positive lines for development time, pupation, survival and wing length in seven of eight comparisons. Transmission was mainly maternal and sex-biased: offspring infection tracked the mother (71.2% against 37.5%, *P* < 0.001) and not the father (*P* = 0.13), infecting 97.5% of daughters but 45.0% of sons from infected mothers (*P* < 0.001). Female prevalence exceeded male prevalence in 23 of 27 generations. Virgin and mated adults did not differ detectably in prevalence. That MB prevalence and intensity increased without selection despite imperfect maternal inheritance and no consistent fitness effect implies that horizontal transmission contributes to its spread.

**IMPORTANCE:** Malaria control depends on bed nets, insecticides and drugs that must be replaced every year, while resistance erodes their impact. A self-sustaining alternative is a natural microbe that lives inside mosquitoes, blocks transmission of the malaria parasite and spreads on its own. Over 32 generations of a laboratory colony, with no selection on our part, one such microbe, *Microsporidia MB*, spread from 16% to 86% of *Anopheles arabiensis* mosquitoes at no consistent cost, while infections grew more intense, the state in which blocking is strongest. Mothers transmitted the symbiont to almost every daughter but fewer than half their sons, leaving a gap that inheritance alone cannot explain and implicating adult-to-adult transfer at mating in sustaining this malaria-blocking symbiont.

## Introduction

Malaria killed an estimated 610,000 people in 2024, and cases increased again to 282 million (1). Progress has stalled: insecticide resistance, outdoor and residual biting, maintenance of coverage costs and partial artemisinin resistance are eroding tools responsible for two decades of gains (2, 3, 4), with resistant mosquitoes now surviving contact with treated nets (5, 6). The priority is therefore interventions that act through new mechanisms and sustain their effects between rounds of conventional control (7). Inherited symbionts offer a different approach: a parasite-blocking agent carried between generations by the mosquitoes themselves, whose contribution depends not only on blocking efficacy but on transmission between hosts and effects on host fitness. The most advanced of these is *Wolbachia*, a maternally inherited bacterium introduced into *Aedes aegypti* populations to limit transmission of dengue, Zika and chikungunya viruses; releases of the *w*Mel strain reduced dengue incidence in a cluster-randomized trial (8), and *w*Mel is now established in *Ae. aegypti* populations at operational scale. *Wolbachia* spread relies on cytoplasmic incompatibility, a reproductive manipulation that gives infected females an advantage offsetting imperfect maternal transmission. This has a prevalence threshold below which infection is lost and above which it establishes (9, 10). However, stable, high-intensity *Wolbachia* infections have not been achieved in African *Anopheles* that are primary malaria vectors (11, 12). This gap has driven the search for symbionts that occur naturally in *Anopheles* and are already adapted to their hosts. Cytoplasmic incompatibility is not unique to *Wolbachia*, but outside it the trait is rare, described in only a few other symbiont lineages such as *Cardinium* and *Rickettsiella* (13, 14). An important question is how such a symbiont could spread and persist without a reproductive manipulation like cytoplasmic incompatibility. Two routes are possible: high-fidelity maternal transmission combined with a fitness benefit to infected hosts, or horizontal transmission between hosts, and the two are not mutually exclusive.

*Microsporidia MB* (MB) is one such naturally occurring candidate for symbiont-based malaria control. MB-infected *Anopheles arabiensis* are refractory to *Plasmodium falciparum* with no detected loss of fecundity or survival (15), and in wild populations in western Kenya MB infection is associated with substantially reduced *Plasmodium* infection (16). Protection depends on infection intensity and is strongest in high-intensity infections, so a symbiont that persists at low intensity would have much lower impact. MB is transmitted maternally through germline stem-cell lineages and is primarily localized to reproductive tissues (17, 18), and infected males have been shown to transmit it to uninfected females at mating while being more sexually competitive than uninfected counterparts under laboratory conditions (19–21). These observations identify several transmission routes, but their relative contributions to colony-level persistence remain unresolved.

Symbiont persistence comes down to three factors: vertical transmission, horizontal transmission and the symbiont’s effect on host fitness. Infection intensity matters too, because it is a known driver of transmission rate in MB and other symbionts. Imperfect maternal transmission can be offset by fitness advantages to infected hosts or by additional transmission routes, but whether this compensation is sufficient can only be judged across generations. We therefore followed MB through 32 generations of an unselected *Anopheles arabiensis* colony and four derived lines, and compared MB-positive with MB-negative lines in two pairs held side by side, under one rearing protocol: a multiple-family selected pair, sibling lines split from one cohort reared from MB-positive mothers, and a reciprocal-intercross pair sharing one genetic background, generated by crosses among all four parental infection-status classes, which allowed offspring infection to be partitioned between maternal and paternal status. We measured six life-history traits in both pairs and in four unselected MB-positive lines, eight lines in all. MB rose from 16% to 86% of the colony and its infection intensified, at no consistent cost to the mosquitoes. Maternal transmission was incomplete and strongly sex-biased towards daughters, so inheritance alone cannot account for the increase. Horizontal transmission is therefore implicated in MB’s spread, which separates the conditions required for invasion from those required for long-term maintenance.

## Results

### MB spreads and intensifies over 32 generations

The founder colony was established from the pooled offspring of MB-positive field-collected females and thereafter maintained for 36 generations without further selection on MB status; four lines (A–D) were separated from it at generations 14, 17, 17 and 24 and likewise left unselected. Two pairs of MB-positive and MB-negative lines were derived for the fitness comparisons: a multiple-family selected pair (MFS+, MFS−) split at generation 22, and a reciprocal-intercross pair (RI+, RI−) established at generation 26 **(Fig. 1).**

**Figure 1.**
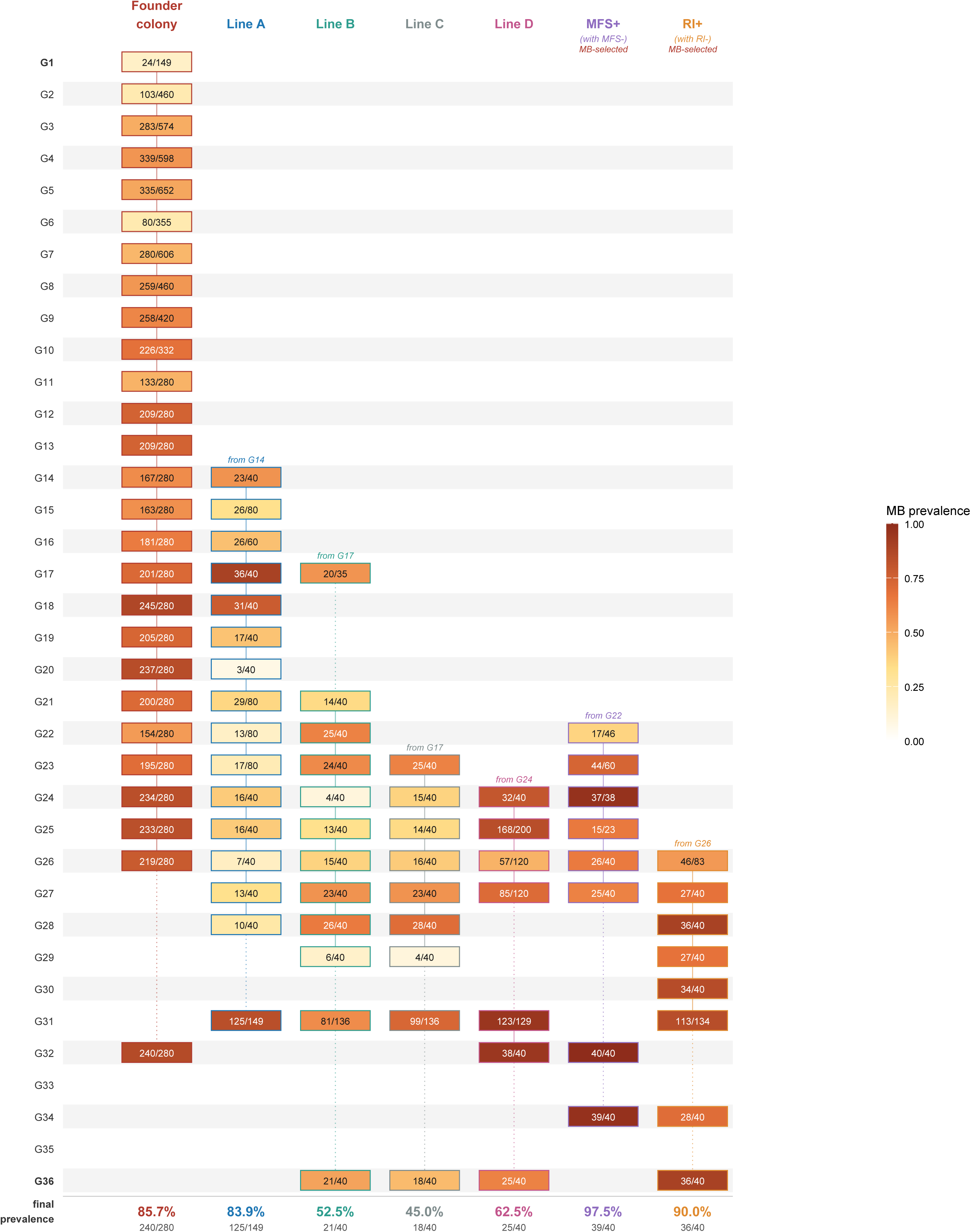
Pedigree of the *Anopheles arabiensis* colony lines carrying *Microsporidia MB*, with prevalence at every screening occasion. Each column is a colony line and each row a generation of the founder colony, from generation 1 to 36. Every box is one screening occasion, placed at the generation that line had reached when screened, giving MB-positive mosquitoes over the number screened and shaded from white at 0% to dark red at 100%; spines join consecutive screens and are dotted where a line was not screened. Establishment generation is shown above each line’s first box and final prevalence beneath its column. The founder colony (red) was screened 27 times; lines A to D were derived without selection on MB status at generations 14, 17, 17 and 24; MFS+ (purple) and RI+ (orange) date from generation 22, RI+ first screened at generation 26. MB-negative sister lines were kept in parallel and are not shown. In total, 12,795 mosquitoes on 87 occasions.

MB spread without being selected for. In the founder colony prevalence rose from 16.1% (24 of 149) at generation 1 to 85.7% (240 of 280) at generation 32 **(Fig. 2A)**, and it rose across the seven screened populations by a factor of 1.08 (95% Confidence Interval 1.07-1.09) in the odds per generation (generation: χ²₁ = 850.5, *P* < 0.001; population: χ²₆ = 599.5, *P* < 0.001; n = 12,555 mosquitoes). Prevalence in the founder colony stayed higher than in every derived line, including the two MB-selected lines (odds ratio 0.58 for MFS+ and 0.54 for RI+ relative to the founder colony, *P* ≤ 0.002). The two MB-selected lines did not differ from each other (*P* > 0.99) and were higher than lines A, B and C (odds ratios 2.38-2.94, all *P* < 0.001) but not than line D (*P* ≥ 0.55), which was itself the highest of the four unselected lines; lines A, B and C did not differ from one another **(Table S1 in the supplemental material)**.

**Figure 2.**
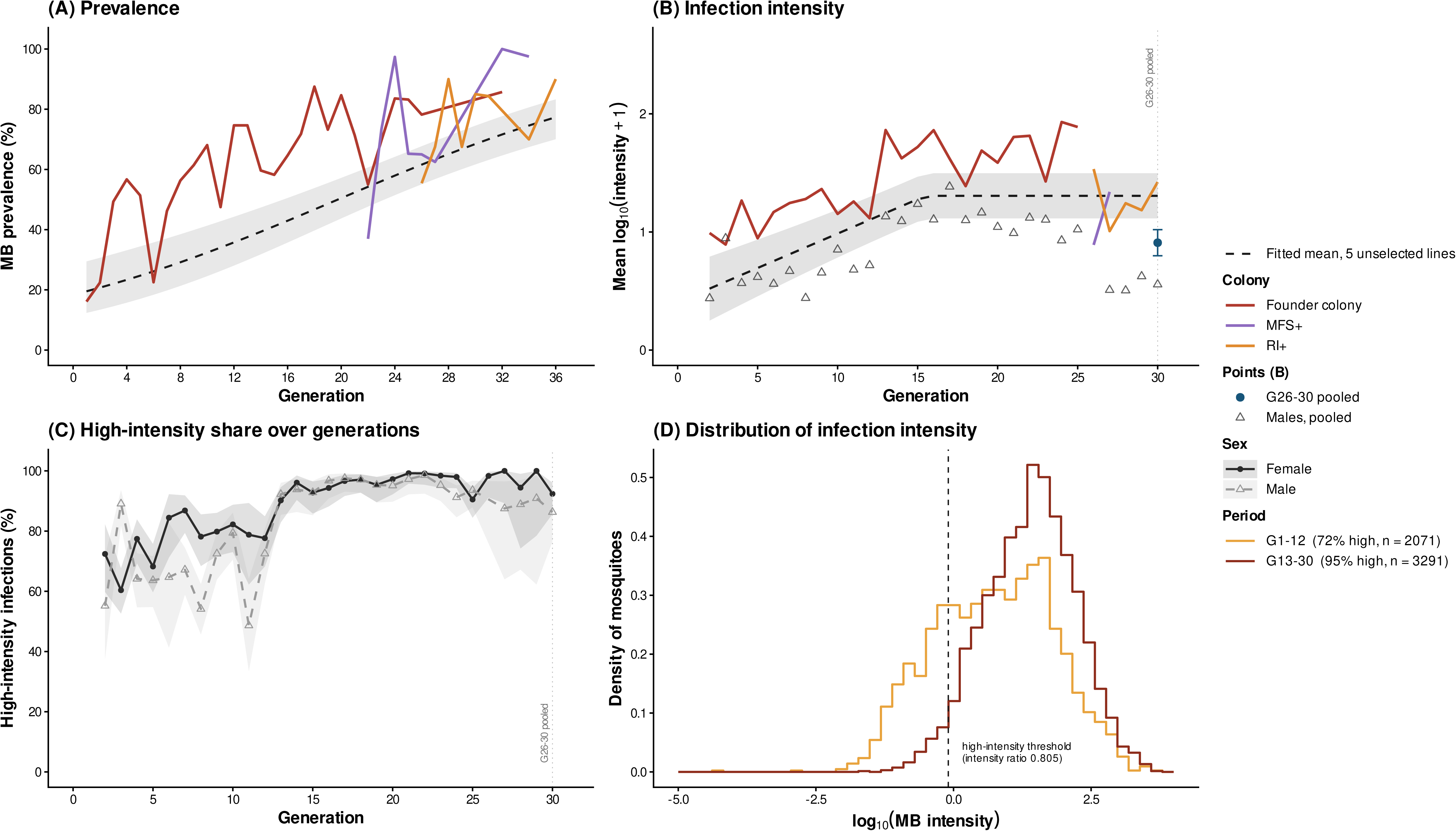
*Microsporidia MB* prevalence and infection intensity across 36 generations of laboratory colonization of *Anopheles arabiensis*. **(A)** Prevalence at each screening occasion: the founder colony (red) and the two MB-selected lines, MFS+ (purple) and RI+ (orange), with the 95% confidence band of a quasi-binomial model including colony line. **(B)** Intensity among MB-positive mosquitoes as mean log₁₀(intensity + 1): females of the three focal lines in the same colors, open grey triangles the male mean pooled across lines, the blue point the five unselected lines pooled over generations 26 to 30 (mean ± 95% CI), when the founder colony was not screened. The dashed line is a segmented rise-then-plateau fit with its 95% interval. **(C)** Proportion of infections in the high-intensity class by generation, females (black circles) and males (grey triangles), Wilson 95% intervals. **(D)** Distribution of intensity for generations 1 to 12 (amber, n = 2,071) and 13 to 30 (dark red, n = 3,291); the dashed line marks the high-intensity threshold, an intensity ratio of 0.805 (log₁₀ = −0.094).

Infections also became more intense, but only for the first half of the series **(Fig. 2B)**. Mean log₁₀(intensity + 1) rose by 0.058 units per generation (SE 0.008, *P* < 0.001) until generation 15.5 (profile interval 12.50-28.25) and then held at 1.31 (1.11-1.50); the change of slope improved on a straight line (F₁,₃₁ = 4.85, *P* = 0.035) and the fit accounted for 68% of the variation among batches. The distribution shifted with it. The share of infections in the high-intensity class, the class in which blocking is strongest, rose steadily in both sexes (odds ratio 1.14 per generation in females and 1.13 in males, both *P* < 0.001; **Fig. 2C**). Between generations 1-12 and 13-30 the median relative quantity rose from 4.8 to 21.9, and the high intensity share from 72.3% to 95.3% (1,497 of 2,071 against 3,135 of 3,291; both *P* < 0.001; **Fig. 2D**).

Eggs from the RI pair were also sent to a third insectary at icipe’s Mbita campus, near Lake Victoria, which runs under natural daylight at ambient temperature. The RI+ line persisted there. Across its four generations at Mbita, corresponding to founder generations 33 to 36, prevalence was 91.0% (87.78–93.44; 364 of 400) and did not change across generations (χ²₃ = 6.1, *P* = 0.11), with 80.5% of infections in the high-intensity class. Its RI− sister line remained uninfected (0 of 52) **(Table S2).**

### MB carries no consistent cost

Six life-history traits were compared between MB-positive and MB-negative lines in both pairs, against the four unselected MB-positive lines as a reference **(Fig. 3)**. MB status left development time unchanged (F₁,₇ = 0.01, *P* = 0.91; **Fig. 3A**). Pupation was lower in RI− than in RI+ (86.6% against 97.6%) but not in the MFS pair (97.2% against 95.6%; interaction χ²₁ = 6.73, *P* = 0.009; **Fig. 3B**), and the RI− shortfall came entirely from its two trays in replicate 1, which pupated at 75.0% and 76.0% against 97.6% for the same line in replicate 2 **(Table S3)**. Blood-feeding success and egg production both varied widely, but not with MB status: the direction reversed between the two pairs. In the MFS pair the MB-positive line fed and laid less than its MB-negative sister (39.2% against 49.6% fed; 4.3 against 11.3 eggs per female, replicate-2 cage means), and in the RI pair it fed and laid more (56.3% against 37.1%; 10.6 against 9.9). Feeding was offered and eggs collected per cage, and with eight cages per trait neither difference was separable from the variation between cages of the same line, which was larger still (feeding *P* = 0.56, 95% CI on the MFS difference −63.4 to +39.9 percentage points; eggs *P* = 0.34, −10.91 to +4.56 eggs per female; **Fig. 3C** and **3D**; **Table S4**).

**Figure 3.**
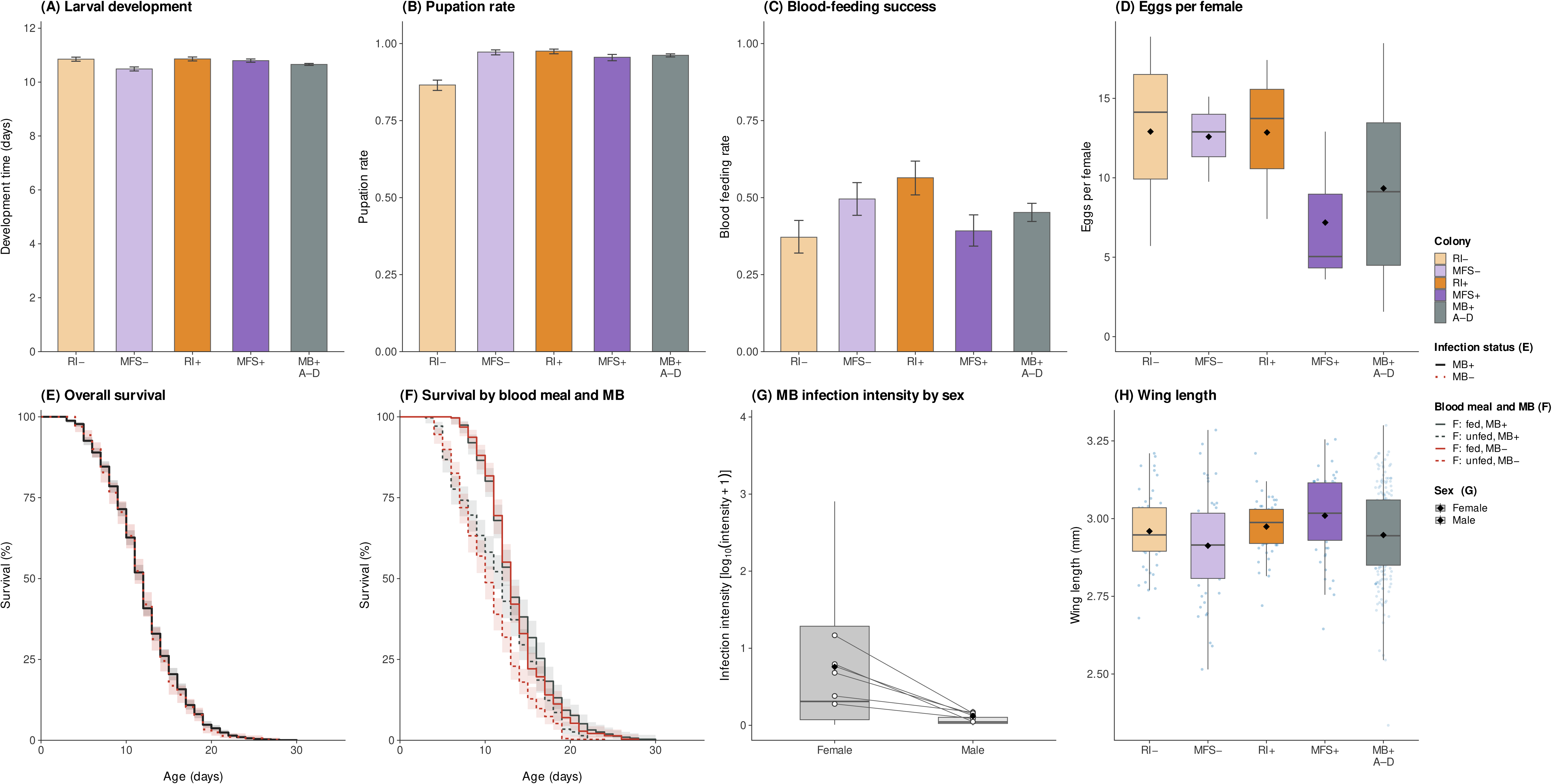
Carrying Microsporidia MB has no consistent cost across the life history of *Anopheles arabiensis.* Each MB-selected line is shown against its own MB-negative sister line, kept in parallel from the same split, and against the four MB-positive colonies never selected on MB status (lines A to D, pooled). Colors follow Figures 1 and 2: RI orange, MFS purple, the MB-positive line in full color and its sister in a pale tint, the unselected reference grey. **(A)** Larval development time and **(B)** pupation rate, mean and 95% CI. (C) Blood-feeding success of replicate-2 females (Wilson 95% CI) and (D) eggs per female, from replicate-1 line totals and replicate-2 cages; boxes are those values, the diamond the mean. (E) Kaplan-Meier survival of females by MB status (solid MB-positive, dotted MB-negative) and (F) survival by blood meal and MB status, fed solid and unfed dashed, MB-positive dark and MB-negative red; shaded bands are 95% confidence intervals. **(G)** Intensity as log₁₀(intensity + 1) for each sex at the day-17 census, so every mosquito compared is the same age; open circles are the six colony means. **(H)** Wing length. Sample sizes, replicate structure and models: Text S1 in the supplemental material. Panels C and F use the second replicate only; in the first, fed and unfed females shared a cage after the blood meal, so later survival could not be attributed to feeding status. Bars in A, B and C and boxes in G and H summarize individual mosquitoes; boxes in D show cage and line-level values. The pupation interaction in B comes from the two replicate-1 trays of RI−. The unselected reference pools four colonies.

Nor did MB alter survival. Females lived as long in the MB-positive lines as in their MB-negative sisters (median lifespan 12 days in both groups; log-rank test, *P* = 0.41; **Fig. 3E**), and females that took a blood meal lived 3.12 days longer (95% CI 2.00–4.25, paired cage means, *P* < 0.001; **Fig. 3F**). A cage-clustered Cox model agrees and bounds the effect: hazard ratio 0.96 (95% CI 0.68– 1.35). The same model found no modification of the blood-meal benefit by MB status (*P* = 0.57). Infection intensity itself was strongly sex-biased: among infected mosquitoes of the same age, females carried 0.62 log₁₀ units more than males (95% CI 0.51-0.73, *P* < 0.001; median relative quantity 1.0 against 0.1), in every one of the six MB-positive colonies (*P* = 0.031; **Fig. 3G**). Wings were longer in MFS+ than MFS− by 0.097 mm (95% CI 0.038-0.155, *P* < 0.001) with no difference in the RI pair (*P* = 0.57; interaction F₁,₁₉₇ = 5.03, *P* = 0.026; **Fig. 3H**).

Neither of the two differences is attributable to MB. Across all eight lines the two MB-negative lines fell inside the range spanned by the six MB-positive lines for development time, pupation, survival and wing length in seven of eight comparisons, the exception being RI− pupation, and no trait separated the two groups (Welch *P* ≥ 0.52; **Table S5**).

### MB inheritance alone does not explain its spread

In reciprocal crosses between infected and uninfected parents, an infected mother raised offspring infection from 37.5% to 71.2% (odds ratio 4.22, 95% CI 2.16-8.26, χ²₁ = 19.02, *P* < 0.001) whereas an infected father did not (60.0% against 48.8%, *P* = 0.13), and adding an infected father to an uninfected mother left offspring infection unchanged (40.0% against 35.0%, *P* = 0.82). Transmission from infected mothers was also uneven between the sexes: 39 of 40 daughters but only 18 of 40 sons were infected (97.5% against 45.0%, *P* < 0.001; cross by sex interaction χ²₃ = 23.4, *P* < 0.001) **(Fig. S1; Table S7)**.

Infected mothers transmitted MB to 97.5% of their daughters, so under maternal transmission alone the prevaelnce decline by 2.5% per generation, whereas the observed odds rose by 9% per generation (odds ratio 1.09, 95% CI 1.08 to 1.10) **(Fig. 4A)**. Male prevalence likewise exceeded the maximum attainable from mothers, 0.45 of the preceding generation’s female prevalence, in 24 of 25 generations, by 29.3 percentage points on average and by 16.3 points against the highest rate measured in any cross **(Fig. S2)**.

**Figure 4.**
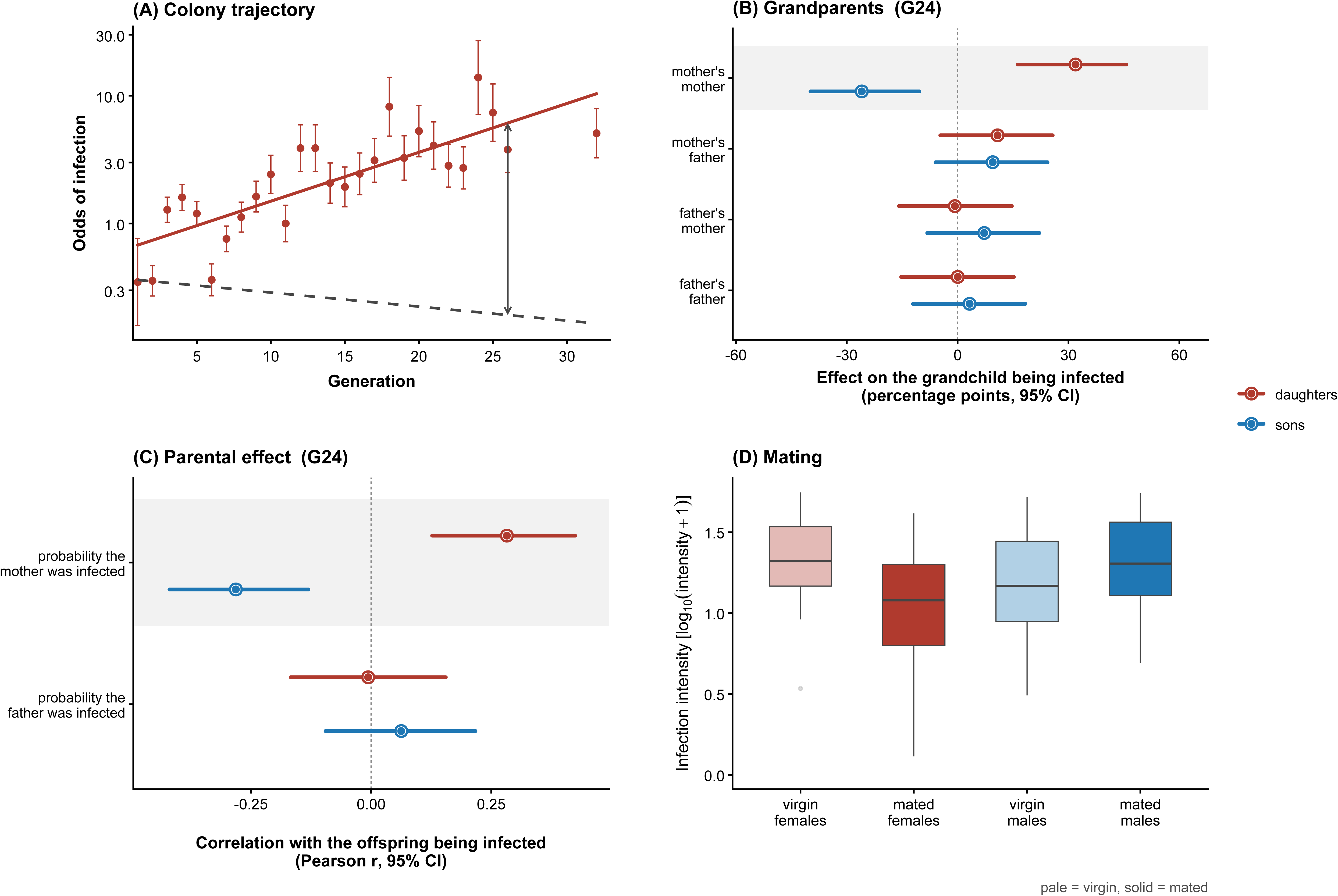
The colony trajectory, the inheritance of *Microsporidia MB* across two generations of the reciprocal-intercross-derived (RI) line, and the effect of mating. Infection status and intensity were measured by qPCR; intensity is the efficiency-corrected ratio of the MB 18S signal to the host S7 signal, plotted as log_10_(intensity + 1). Color denotes sex throughout, red for females and daughters and blue for males and sons; in panels B and C the grey band marks the maternal term, and in panel D fill opacity distinguishes virgin from mated. The key is at the right of the figure. **(A)** Odds of infection in founder-colony females across generations 1 to 32 (points, Wilson 95% confidence intervals, logarithmic axis), with the expectation under maternal transmission alone (dashed; the generation-1 odds multiplied by the transmission rate to daughters, 0.975, per generation) and the observed trend (solid; odds ratio 1.09 per generation); the arrow marks the difference at generation 26. **(B)** Difference in prevalence among G24 grandchildren descended from an infected versus an uninfected grandparent, for each of the four grandparents (148 granddaughters, 157 grandsons), with Newcombe 95% confidence intervals. **(C)** Correlation between the probability that a parent was infected and the infection status of its G24 offspring, for mothers and fathers separately, with Fisher-z 95% confidence intervals. **(D)** Infection intensity in virgin and mated adults screened at five days old, MB-positive individuals only. The G23 reciprocal crosses are in Fig. S1 in the supplemental material.

The sex bias in maternal transmission persisted across two generations and through the maternal line alone **(Fig. 4B)**. An infected maternal grandmother raised granddaughters’ infection by 31.9 (16.29-45.61) percentage points (*P* < 0.001) and lowered grandsons by 25.9 points (10.38-39.83, *P* = 0.001), the two sexes differing sharply (*P* < 0.001); the other three grandparents had no effect on either sex (all *P* ≥ 0.23). Prevalence in the group a mother came from predicted infection in her daughters and, with the opposite sign, in her sons (r = +0.28 and −0.28, both *P* < 0.001), while the father’s group predicted neither (*P* ≥ 0.44; **Fig. 4C**). The colony record shows the same asymmetry over 27 generations: females were more often infected than males in 23 of them (*P* < 0.001), with odds in males 0.75 (0.68-0.81) those in females (*P* < 0.001).

Mated and virgin adults did not differ detectably in prevalence (58.3% against 54.2% in females and 60.0% against 51.7% in males; mating status χ²₁ = 0.985, *P* = 0.32, with no interaction with sex, *P* = 0.73), although with 72 females per group the experiment could only have detected a difference of about 22 percentage points. Infection intensity did differ and mated females carried 0.253 (0.055-0.451) log₁₀ units less than virgin females (*P* = 0.009), with mated and virgin males indistinguishable (*P* = 0.12, **Fig. 4D**).

## Discussion

A maternally inherited symbiont can maintain its prevalence only if infections lost in one generation are replaced, either by a fitness advantage to infected hosts, or an additional horizontal route. In our colony, MB did more than persist: prevalence rose from 16.1% to 85.7% over 32 generations without selection on MB status. This contrasts with a recent multigenerational study of *An. coluzzii* and *An. gambiae* s.l., in which stable infection was established by repeatedly pooling progeny from strongly MB-positive females, but several lines subsequently lost prevalence and intensity between rounds of selection (22). Our finding that all MB-positive colony lines increased in prevalence and intensity without selection indicates that the forces maintaining MB in our colony differed from those in that study.

Vertical transmission alone cannot increase infection frequency. When transmission into the egg is incomplete, the uninfected fraction should increase from one generation to the next unless infected females leave sufficiently more descendants than uninfected females (23). An increase in frequency therefore requires either a fitness advantage to infected hosts or transmission by a route other than the egg.

We detected neither a reproductive advantage nor a consistent fitness cost of MB infection. A recent study of MB in *An. coluzzii* reported that infected females laid fewer eggs than uninfected females (22), but it differed from ours in both host species and the measurement of fecundity: Poulton et al. (2026) counted eggs per female, whereas we counted eggs per cage, a design that could miss a small reduction. Within our study, the reciprocal-intercross pair provides the stronger comparison because the lines shared a genetic background through crosses spanning all four parental infection-status combinations. No trait favored the uninfected line in that pair. Differences favoring an uninfected line occurred in the multiple-family pair or in cage-level traits, where variation among cages within a line exceeded differences between lines. We therefore interpret them as sampling variation, while recognizing that our design would not detect a small cost. A cost large enough to compound incomplete inheritance would have reduced MB, and an advantage large enough to offset it would have appeared in the paired lines; neither occurred.

Maternal transmission was also incomplete. Offspring infection followed maternal status (71.2% against 37.5%), but among offspring of infected mothers 97.5% of daughters and only 45.0% of sons were MB-positive. The shortfall that bears on inheritance is the 2.5% of daughters left uninfected, which on its own predicts the odds of infection falling by about 2.5% per generation; the much larger deficit in sons bears on male prevalence rather than on what mothers pass into the next maternal generation. Thus, each generation lost infections that maternal inheritance did not replace. Incomplete inheritance, in the absence of a compensating fitness advantage, cannot explain the increase we measured.

The possible complements to incomplete maternal transmission are reproductive manipulation, a fitness benefit, and horizontal transmission. MB is not known to manipulate host reproduction, and we detected no consistent fitness benefit. Horizontal transmission is therefore the most likely explanation, although two of these exclusions rest on absence of evidence, and drift in a colony of this size cannot be ruled out. Vertically transmitted microsporidians can spread horizontally through spores released into the environment or through contact between adults (24–26). In MB, transmission from infected males to females at mating has been demonstrated, and infected males mate more often and compete better for mates than uninfected males (19–21). Spores in MB-infected eggs raise the possibility of an environmental route, although that route remains untested. The increase in our colony therefore appears to have been complemented by horizontal transmission.

As we monitored prevalence across generations, we also compared infection in females and males. Females were infected more often than males and carried more MB than males of the same age in every infected line. The basis of this difference is unclear. It could reflect lower MB levels in the male gonad, which would place more male infections near the assay’s detection limit, or greater loss of MB during pre-imaginal development in males (17, 18). A separate study of a colonized *An. arabiensis* line reported the same difference in intensity without a difference in prevalence (27), showing that the two measures need not change together. Males may nevertheless contribute to transmission: MB occupies the male germline and sperm, and transmission from males to females at mating has been demonstrated, although paternal transmission directly to offspring has not (17, 19–21).

Since sexual transmission of MB has already been demonstrated, we asked whether our data indicate that mating accounts for part of the increase in prevalence. Virgin and mated females did not differ detectably in prevalence, but the experiment had limited power because more than half of the virgin females were already infected and mosquitoes were screened within two to three of mating. Only a minority of mated females could acquire a new infection, and a large fraction of those would have needed to do so for prevalence to shift detectably. Mean intensity also did not increase after mating. This argues against mating augmenting established infections, although it does not exclude the acquisition of infections that were too recent or too faint to detect. In other experiments, two days of cohabitation was sufficient for transfer from infected males to females (19–21), so contact time is unlikely to explain the result. A time course beginning with MB-negative females will be needed to measure acquisition directly.

The crosses provide additional, although indirect, evidence that males are not transmission dead ends. Offspring of infected fathers were infected somewhat more often than offspring of uninfected fathers, although the difference was not significant (*P* = 0.13), and it occurred only when the mother was also infected. This pattern is consistent with an infected father transmitting MB to the mother at mating rather than directly to the offspring, but it could also reflect paternal transmission to offspring or inherited differences in susceptibility. MB has been detected in the male gonad, and related microsporidia have been recovered from semen (17, 25), so paternal transmission is biologically possible. Our data cannot distinguish these alternatives. A design beginning with MB-negative females, together with controls using uninfected brothers of infected males, would separate transmission to the mother from direct paternal transmission and genetic effects.

These conclusions apply to laboratory conditions rather than to natural mosquito populations. Our colony lacks the natural swarm structures and the aquatic environments that possible alternative microsporidian transmission routes would require, and 32 generations of laboratory maintenance may have selected for enhanced maternal transmission and reduced fitness costs. Field populations may therefore show lower inheritance fidelity and greater fitness costs than the colony phenotype suggests, and transmission dynamics and fitness effects should be evaluated under natural mating and breeding-site conditions before these findings are extrapolated to wild populations. Persistence was not confined to one tightly controlled insectary, however: the RI+ line held its infection across four generations at Mbita, where temperature, humidity and light are uncontrolled.

MB spread through our unselected *Anopheles arabiensis* colony, reaching most mosquitoes and increasing in intensity without a consistent fitness cost. Because maternal transmission was incomplete, inheritance alone cannot explain this increase. Horizontal transmission, most plausibly through mating, may have supplied the missing route, but our experiments do not establish how. Resolving this question, and measuring transmission and fitness under field-relevant conditions, will determine whether MB can spread and persist in wild populations. That distinction matters for deployment: an infection that only persists must be repeatedly released, whereas one that increases can spread from a smaller introduction. Our colony shows that such spread is possible; whether it occurs in the field remains unknown.

## MATERIALS AND METHODS

### 1) Mosquito collection and founder colony establishment

Blood-fed *Anopheles* females were collected with mouth aspirators from indoor resting sites around the Ahero irrigation scheme, Kisumu County, western Kenya (0.1661° N, 34.9190° E) in July 2024, a population where *An. arabiensis* accounts for 99.6% of the *An. gambiae* complex (28), and transferred to icipe’s insectaries at Duduville campus, Nairobi. Gravid females were placed individually into 1.5 mL microcentrifuge tubes lined with wet cotton wool and filter paper for oviposition. After oviposition they were identified morphologically as *An. arabiensis*, an identification later confirmed by PCR with 100% agreement, and each female of this collected generation (G0) was screened individually for MB, her offspring kept separate until her status was known. Of 512 females that oviposited, 46 were MB-positive, and the pooled offspring of those females (261 pupae) founded the colony at generation 1. Because the mothers were screened after oviposition, only their offspring and not the screened females were retained for breeding. Apart from this selection on the collected generation, the founder colony was maintained without further selection on MB status, with 20 males and 20 females screened at random each generation.

### 2) Rearing conditions and colony maintenance

The founder colony was reared under standard conditions: larvae in trays holding 1 L of distilled water at 30 ± 2 °C and fed Tetramin baby fish food daily; adults at 26 ± 2 °C under natural daylight with ad libitum 10% glucose; and females blood-fed on restrained anesthetized mice four to six times per generation (animal procedures approved by KEMRI Scientific and Ethics Review Unit (SERU), see **Ethics statement**). All larvae produced were retained to found the next generation, and a minimum of 20 males and 20 females were sampled at random each generation for screening after eggs had been collected **(Fig.1)**. The founder colony was kept under these conditions throughout.

Derived lines were moved to an optimized, synchronized protocol at the generation each was established and kept on it thereafter, in a separate climate-controlled insectary at Duduville campus (walk-in incubator at 27 ± 1 °C and 80 ± 2% relative humidity under a 12h light: 12h dark) (29). That protocol, introduced for experimental lines between generations 14 and 24, standardized larval density to 400 per tray on a fixed daily Tetramin regimen (day 0: 0.03 mg/larva, day 1: 0.04 mg, day 2: 0.06 mg, day 3: 0.08 mg, day 4: 0.13 mg, day 5 to pupation: 0.23 mg), and gave females exactly one Hemotek membrane blood meal (sheep gut membrane, cow blood) per generation; the sampling of 20 males and 20 females per cage every generation for screening was maintained. Each population was therefore maintained under a single protocol throughout, so trends within a population are not attributable to changes in rearing; because protocol is confounded with line identity, comparisons between the founder colony and the derived lines are not interpreted as protocol-independent.

### 3) Third insectary (Mbita campus)

Egg papers from the reciprocal-intercross MB-positive and MB-negative lines (RI+ and RI−) were transported from Nairobi to the insectary at icipe’s Thomas Odhiambo Campus, Mbita, on the shore of Lake Victoria. That insectary is not climate-controlled: larvae and adults were held under natural daylight and ambient temperature and humidity, while larval density, the daily feeding regimen and blood-feeding followed the synchronized protocol used for the derived lines in Nairobi. Both lines were reared there for four generations, which correspond to founder generations 33 to 36. RI+ was screened at every generation by the molecular methods described below (119, 122, 62 and 97 mosquitoes, 400 in all), and 343 of its 364 MB-positive samples were also quantified for infection intensity. RI− was screened at the first generation only, as a contamination control (52 mosquitoes). Because the three insectaries differ in several conditions at once, the comparison with Nairobi is of persistence, not of any single environmental variable.

### 4) Colony line designs

Eight derived lines were used, six MB-positive and two MB-negative, all derived from the founder colony and maintained under the synchronized protocol once established. Generation numbers (G0 to G36) refer to the founder-colony generation at which each step occurred. Unless otherwise stated, MB-positive and MB-negative refer to infection status within one of the comparison pairs identified below.

Four independently derived maintenance lines (A, B, C and D) were established from the founder colony at generations 14, 17, 17 and 24, each founded from egg papers sampled at random without regard to infection status and maintained thereafter without MB selection, to test whether persistence is reproducible across independent rearing trajectories.

The multiple-family MB-status-selected pair (MFS+, MFS−) was established at generation 22. Of 38 females sampled from the founder colony, 16 were confirmed MB-positive; because maternal transmission is incomplete their offspring included both infected (n = 60) and uninfected (n = 56) individuals, and MB-status-defined offspring from this shared multi-family cohort founded the two lines, giving both a common source population. Infection status was screened every generation, MB-positive individuals propagating the positive line and MB-negative individuals the negative line; the MB-negative line reached 100% negative within five generations, and both lines were under active selection for five generations in total. The design was intended to maximize comparability of source ancestry and may have increased similarity in maternal ancestry, but the maternal families contributing founders were not recorded, so mitochondrial haplotypes were not verified, and the lines are not assumed to share nuclear backgrounds.

The reciprocal-intercross-derived pair (RI+, RI−) began at generation 22 with 500 adults sexed at the pupal stage, originating from 122 MB-positive and 77 MB-negative females (61% MB-positive overall). The G23 generation comprised four parental cross classes: MB+♀ × MB−♂ (A, n = 227), MB−♀ × MB+♂ (B, n = 226), MB+♀ × MB+♂ (C, n = 214) and MB−♀ × MB−♂ (D, n = 231); these classes also provided the infection-status combinations used to evaluate maternal and paternal contributions to offspring infection. At G24 their descendants were reciprocally intercrossed into eight intermediate lineages (A×C, A×D, B×C and B×D, in each direction; 547 offspring), and at G25 the resulting AC×BD and AD×BC lineages were intercrossed again (189 offspring), admixing ancestry from all four parental classes into four final lineages. Final offspring were screened and founded the MB-positive and MB-negative lines, which then underwent four generations of selection on infection status. Relative to the multiple-family design this scheme drew on more parental classes and cross directions and may therefore retain greater genetic heterogeneity, even as it reduces systematic differences associated with any one parental group.

Host genotypes were not measured, so both designs reduce rather than eliminate background differences. Together, lines A to D, MFS+ and RI+ give six derived MB-positive screening lines; with the founder colony these are the seven MB-positive screening populations used in the prevalence analysis, and MFS− and RI− are the two MB-negative comparison lines used in the fitness assays.

### 5) Phenotypic and fitness assays

Development time and pupation were recorded for 12,000 larvae across the eight lines. The four MB-status comparison lines (MFS+, MFS−, RI+, RI−) contributed 6,400 larvae in 12 trays, two 400-larva trays per line in replicate 1 and one 800-larva tray per line in replicate 2, yielding 6,031 recorded development times, and lines A to D contributed a further 5,600; both traits were recorded against the original individual and tray identifiers. Eggs were counted per cage with female denominators (replicate 1, four colony totals, 11,520 eggs from 720 females; replicate 2, eight cage records, 11,484 eggs from 1,311 females); replicate-1 cage identities were unavailable. Female survival used 2,394 females in 28 cages of replicate 2 (2,394 deaths, none censored); the dataset holds no males and no replicate-1 adults, so sex-specific adult survival could not be estimated. Blood feeding and the fed-versus-unfed comparison used the 1,313 females of the 16 cages of the four comparison lines, all with recorded deaths. Wing length was measured on 201 mosquitoes of the four comparison lines. These traits support comparison rather than measure lifetime reproductive fitness. For the comparison of infection intensity between the sexes, adults of the six MB-positive lines were sampled at the day-17 census, so that every mosquito screened was the same age.

### 6) Mating-associated transmission assay

Pupae from the founder colony at generation 22 were sexed and held in sex-specific cages, so that one cohort (60 males, 72 females) remained virgin in separate male and female cages. A second cohort of the same generation and the same size (60 males, 72 females) was housed with the opposite sex after emergence. Both cohorts were screened at the same age (5 days old), four days after the mating period, by the molecular methods described below; prevalence was compared between cohorts within each sex and infection intensity among MB-positive individuals only. Because the mated and virgin mosquitoes are different individuals, the assay compares cohorts rather than following infection within an individual, and tests whether mating is associated with a higher prevalence, consistent with new acquisition, or with a change in intensity among infected individuals; it cannot by itself demonstrate transfer during mating.

### 7) Molecular detection and infection intensity quantification

Infection status and intensity were determined for individual mosquitoes, including the mothers and offspring of the reciprocal crosses and of the mating assay. DNA was extracted by ammonium acetate protein precipitation and MB detected by PCR targeting the 18S rRNA gene with the MB18SF/MB18SR primers (15, 17, 20). PCR was run on a ProFlex cycler and qPCR on a MIC cycler (Bio Molecular Systems, Australia) with HOT FIREPol reagents (Solis BioDyne, Estonia). The PCR reactions were carried out in a final volume of 10 µL, which contained 2 µL of HOT FIREPol EvaGreen, 0.3 µL of each primer (5 pmol µL⁻¹), 1 µL of DNA template and 6.4 µL of nuclease-free water. Cycling conditions included an initial denaturation at 95°C for 15 min followed by 35 cycles of denaturation at 95°C for 30 s, annealing at 62°C for 30 s and extension at 72°C for 30 s with a final extension at 72°C for 5 min. The S7 forward and reverse primer sequences used for the host were S7F (5′-TCCTGGAGCTGGAGATGAAC-3′) and S7R (5′-GACGGGTCTGTACCTTCTGG-3′) (15). Positives were quantified by relative qPCR with the same primers, normalized to the host Anopheles ribosomal protein S7 gene, with melt-curve analysis to check amplification specificity; intensity is reported as a unitless, efficiency-corrected MB:S7 ratio, (1 + E_S7)^CT_S7^ / (1 + E_18S)^CT_18S^. MB-positive individuals were classed as incipient (≤0.1), low (>0.1 to <0.805) or high (≥0.805) intensity; these are operational classes for this study, and their relation to blocking is addressed elsewhere (16). Negative calls required S7 amplification and the MB Ct value >29 or the melt curve different from that of the positive control. To confirm amplification specificity, melt-curve analysis was carried out over the temperature range of 82–84°C.

### 8) Statistical analysis

Analyses used R 4.5.2, with two-sided tests and a threshold of *P* < 0.05. Estimates carry 95% confidence intervals and the degrees of freedom of their test. Means are given to one decimal place and intervals to two. Each mosquito contributes one terminal measurement, because screening is destructive. Full model specifications and sample sizes are in **Text S1** in the supplemental material; the analysis script **(03_Analysis_and_Figure_Code.R)** regenerates every statistic and figure.

Mosquitoes sharing a tray or a cage are not independent, so larval traits used a tray random intercept over twelve trays, adult survival (28 cages) was compared between MB groups with a log-rank test, and the effect of a blood meal between eight matched pairs of cages, and blood feeding and egg production were analyzed at the level of the cage, on eight and eight cages respectively, because the blood meal and the egg paper were provided per cage. MB status varies between lines and not within them, so the eight lines are also compared at the level of the line **(Table S5)**.

Prevalence was fitted by binomial GLM on screening population and centered generation (12,555 mosquitoes, generations 1 to 32, out of 12,795 mosquitoes screened across generations 1 to 36 in **Fig.1**), with likelihood-ratio tests and Tukey-adjusted contrasts between populations. Infection intensity, defined above and expressed as log10(intensity + 1), was fitted against generation by segmented rise-then-plateau regression on batch means weighted by batch size, with colony line as a fixed factor and the breakpoint located by profiling. Intensity classes were cut on the ratio at 0.1 and 0.805. The colony trajectory is the odds of infection among founder-colony females, reported as an odds ratio per generation and set against the expectation under maternal transmission alone (the generation-1 odds multiplied each generation by the transmission rate to daughters in the crosses). Grandparental effects were differences in prevalence with Newcombe intervals and Fisher exact tests, and parental associations were Pearson correlations with Fisher-z intervals **(Text S1)**. Larval traits used mixed models with a tray random intercept; survival used a log-rank test (MB status) and paired cage means (blood meal), with cage-clustered Cox models as sensitivity analyses; proportional hazards held in the MB comparison and failed for feeding status, so hazard ratios are not used as the headline summary; the sex difference in intensity used a mixed model with colony as a random intercept on the day-17 census; cage-level traits and wing length used linear models. In the crosses, parental status was assigned from a screened subset of each parental group and not from every parent, so those estimates, and the second-generation estimates that descend from them, are associations with parental group rather than individual transmission probabilities. Contrasts within a family of tests were adjusted by Holm.

## Data and code availability

All datasets, analysis code and the scripts that regenerate every figure and the generated outputs are publicly available at https://github.com/allanmuohi20/microsporidia-mb-persistence. The script writes statistics_report.txt, which lists every value reported in the manuscript and Supplementary Information.

## Author contributions

PB conceived, designed and supervised the colony establishment and laboratory experiments, supervised the statistical analysis and wrote the manuscript. SBA contributed to the statistical analysis. PB, SMO, MMA, CO, POO, ZMK, SAO, DMN reared mosquitoes, performed the experiments, screened and analyzed the samples. ANM performed the statistical analysis. JKH supported the work. All authors read and approved the manuscript.

## Conflict of interest statement

The authors declare no conflict of interest.

## Funding

This study was supported by Open Philanthropy (SYMBIOVECTOR) and the Gates Foundation (INV-0225840).

## Ethics statement

All procedures involving mosquito feeding assays on restrained mice were reviewed and approved by the KEMRI Scientific and Ethics Review Unit (SERU) under Protocol No. NON-KEMRI 4520, “Development of a Transformative and Sustainable Strategy for Malaria Control Using Symbiont-Based Transmission Blocking.”

## Acknowledgments

We thank the icipe main insectary team, led by Jeniffer Thiong’o and Peris Wambui, for their assistance throughout the mosquito rearing process of the founder colony. We are grateful to the field team, Fidel Otieno and Gerald Ronoh, for their support during the collection of gravid female mosquitoes. We also acknowledge our project administrator, Faith Kyengo, for her essential coordination and facilitation of project activities.

## Supplemental material

**Fig. S1.** Prevalence in G23 offspring of the four reciprocal crosses, by parental infection status, 20 offspring of each sex per cross, with Wilson 95% confidence intervals. Parental status was assigned from a screened subset of each parental group, so parents recorded as uninfected were not individually verified.

**Fig. S2.** MB prevalence in males of the founder colony compared with the maximum attainable by maternal transmission, calculated as the transmission rate to sons multiplied by the prevalence of the preceding generation’s females. The shaded band spans the rates measured in the reciprocal crosses, 0.45 and 0.65.

**Text S1.** Statistical analysis.

**Table S1.** Pairwise contrasts between the seven screening populations.

**Table S2.** The reciprocal-intercross pair after transfer to the Mbita insectary.

**Table S3.** Pupation by line, replicate and tray.

**Table S4.** Blood feeding and eggs per female, every cage.

**Table S5.** The four traits tested at the level of the colony line.

**Table S6.** Life-history traits by line.

**Table S7.** Pairwise contrasts between the four reciprocal crosses.

